# Probabilistic decomposition enables analytical model discovery in high-dimensional systems

**DOI:** 10.64898/2026.12.12.773591

**Authors:** Grady Kestler, Sergio Branciamore, Andrei S. Rodin

## Abstract

Discovering explicit and “readable” mathematical relationships in high-dimensional observational data is a key challenge in biomedical machine learning. We use Bayesian networks to decompose this otherwise combinatorially intractable problem into local equation discovery tasks, and learn sparse analytical representations of local conditional probability distributions without prespecified structural and/or dynamical model. The resulting equations follow the joint probabilistic representation and can be interpreted or refined individually. We demonstrate recovery of known functions in synthetic systems and energy reconstruction in a four-state clock model. Applied to 263,000 human hematopoietic cells across 372 genes, the framework connects the global analytical energy landscape to gene-specific thermodynamic analogues and characterizes their variation across erythroid development. When applied to NHANES data spanning 22 clinical variables, the framework yields a compact relationship among triglycerides, HDL cholesterol, and body mass index independently of a well-established insulin sensitivity prediction task and other cardiometabolic indices, thus demonstrating a data-driven route from heterogeneous observational data to explicit, interpretable, and clinically testable hypotheses and criteria. The framework advances AI from prediction alone to unsupervised discovery of compact analytical relationships that can be independently evaluated and refined.

## Introduction

Machine-learning models can achieve high predictive accuracy without revealing the mechanisms that generate the data. This limitation is particularly important in biomedical and physical applications, where identifying the relationships governing a system is often as important as predicting its behavior. Interpretable machine-learning methods are needed to combine the predictive capabilities of black-box architectures with models that are interpretable and scientifically useful.

In physical systems, data-driven methods can identify mathematical models directly from experimental observations, providing an explicit representation of the governing dynamics. Biological systems present a greater challenge because their feature spaces are large and heterogeneous, and the variable relationships may be nonlinear and higher-order. Interpretable machine-learning approaches manage this complexity by imposing sparsity, structural constraints, or logical rules to restrict the space of candidate models. A principal bottleneck in analytical model discovery is the combinatorial explosion of the candidate function library with system dimensionality. In many biological and clinical systems, however, individual variables are involved with much smaller subsets of direct statistical dependencies. Learning such subsets from data makes the search for analytical relationships, per variable, computationally feasible when local direct-dependency (non-transitive) neighborhoods remain sparse.

Here, we develop a procedure that combines the probabilistic structure of Bayesian Networks (BNs) with sparse regression over a library of candidate analytical functions. A BN factorizes the joint probability distribution into local conditional probabilities, transforming the global problem into a collection of local models. We represent each conditional probability as a normalized energy function and perform sparse regression on a candidate function libraryto identify a parsimonious analytical form for each local energy potential. These local potentials, with their conditional normalization terms, define an interpretable analytical energy model of the joint distribution. The resulting framework directly connects probabilistic machine learning and statistical mechanics through data-driven model identification.

For biomedical research, this approach offers a distinct deliverable: rather than starting with an investigator-specified regression model (traditional biostatistics) or returning a black-box prediction (modern neural methods and, to a somewhat lesser degree, decision tree ensemble methods), the procedure pinpoints candidate multivariable relationships and derives their analytical forms directly from observational data. The resulting equations are auditable, evaluable, and can be tested in independent cohorts and against human expert/clinical knowledge. As shown with the NHANES application, the method can recover a clinically recognizable relationship under an unsupervised learning regime, without being trained to predict clinical phenotype(s) for which corresponding criteria and indices were originally developed, and without expert input (although the latter can be introduced and/or reconciled with when desired).

## Previous Work

### Energy Based Models

Energy Based Models [1] (EBMs) define parameterized energy functions, often represented by deep neural networks, which leverage the relationship between an *energy function* and the probability distribution of the data through the Boltzmann-Gibbs distribution. Given the distribution of the data, *p*_*_ (*x*), EBMs learn a parameterized distribution via an energy function, *U*_*θ*_ (*x*),

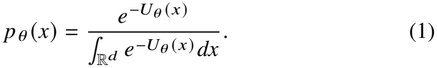

The goal is to learn the optimal parameters *θ*_*_ such that 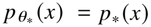 [2].

The parameterized energy function, 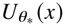, provides a single scalar value of energy for a given input state, which brings numerous benefits compared to other deep learning architectures. Additive energy representations allow multiple model components to be combined within a unified machine learning framework [1, 3]. The energy function is also trained on the density of the data rather than specific classification boundaries, potentially improving out-of-distribution detection for unseen inputs [4–6].

Training EBMs is most commonly done with maximum likelihood estimation of *θ*_*_ [3, 7], contrastive divergence [8], or score matching [9, 10], although each has its pitfalls. Maximum likelihood is computationally demanding due to the intractable normalization requirement in Eq. 1, relying on Markov Chain Monte Carlo sampling or Langevin dynamics [10]. Contrastive divergence approximates likelihood gradients and may be biased by incomplete state space exploration. Score matching avoids direct evaluation of partition function by matching derivatives of log densitities, but can introduce expensive matrix computations [11– 13]. Additionally, discrete-valued data introduce further complications with gradient-based learning due to the inherent discontinuity [14, 15].

Furthermore, when EBMs use deep neural networks, mechanistic understanding of the models is pursued through sensitivity [11, 16] or ablation experiments [17, 18]. Interpretation of the governing relationships defined by the learned energy function remains a challenge for such EBMs.

### Bayesian network modeling

Bayesian networks are probabilistic models represented by Directed Acyclic Graphs (DAGs), which offer a condensed, graphical interpretation of the joint probability distribution of the data [19–21]. In structure learning, Bayesian network reconstruction algorithms identify direct dependencies from the data and generate a factorization of the joint into products of conditional probabilities according to probability chain rule and conditional independences encoded by the DAG

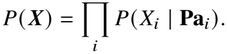

Each conditional probability defines a factor over the node and its parents *D*_*i*_ = {*X*_*i*_, **Pa**_*i*_}. These node groups form cliques in the moralized graph [21]; taking the negative logs of the local factors produces an additive energy representation:

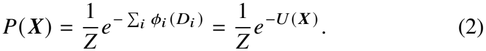

This approach reduces the energy function formulation to learning multiple local energy functions, *ϕ*_*i*_ (*D*_*i*_), factored by the Bayesian network dependency structure. In Eq. 2, the local terms denote effective energies (negative log conditional probabilities), including the normalization terms.

The reliability of the dependencies and cliques depends on the learned structure of the DAG [22–24]. Structure learning of Bayesian networks is an open research question divided into two main classes of algorithms: search-and-score [22, 25, 26] and constraint-based [20, 27]. Despite the computational overhead of search-and-score methods, they frequently outperform constraint-based learning [28, 29]. However, the scalability to large feature spaces makes the constraint-based approaches viable [28], leading to hybrid paradigms tailored for specific applications [30].

Given the Bayesian network structure, the local conditional probabilities are stored, in the discrete case, as Conditional Probability Tables (CPTs) [20]. The CPTs can be constructed or learned from data [23] or specified using expert knowledge. Once the factored CPTs are obtained, individual state probabilities, *P*(***X***), or energies, − ln *P*(***X***), can be probed, providing computationally efficient approaches to inference, using message passing [20, 31] or direct variable elimination [32], and data generation [33].

Parameterizing the CPTs with generalized models is not a new concept. Noisy-OR sequential learning models [20, 34, 35], logistic regression [36–39], Gaussian linear models [40], and neural networks [41–43], have all been employed. Noisy-OR and regression models impose parametric and higher-order interactions/independence restrictions, Gaussian linear models rely on Gaussian distributions, which may not be the case with all data, and deep neural networks make the functional form of the underlying relationships difficult to inspect.

Since dependency structure exists in both the factorization into conditional probabilities and the CPTs themselves, leveraging the CPT structure to inform the network structure learning is a common technique [44– 46]. Such parameterizations then allow for constraining the CPTs, for example, by imposing a low-rank representation [47] or representing them as smooth splines [48]. Alternative representations of CPTs using analytical functions provide a new perspective on the variable dependencies. For example, the authors of Ref. [49] functionalized the CPTs using parameterized sigmoid functions in order to learn context-specific independence.

### Sparse Regression for Model Identification

Like machine learning, traditional modeling techniques propose a model of the system and then fit the parameters to the data. Whereas deep learning architectures, including EBMs, propose multilayer neural networks as the model, mathematical modeling relies on specifying the relationships in a meaningful and interpretable manner. Parameters of each model are still learned using similar optimization techniques.

In addition to using expert knowledge to define the model, researchers use symbolic modeling [50–52] and sparse regression [53, 54] to identify models directly from data. Sparse Identification of Non-linear Dynamics (SINDy) [54, 55] leverages dense temporal data to learn non-linear differential equations which govern the underlying system:

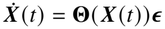

Here, 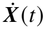 is the time derivative of the data, **Θ** (***X*** (*t*)) is an over-specified library of analytical functions of the variables, and ***ϵ*** is a sparse parameter vector which selects the best-fit functions from **Θ**. The sparseness requirement of ***ϵ*** allows *ℓ*_1_ (LASSO) [53] or *ℓ*_0_ (Sequential Thresholding Least Squares) [54, 56] regression to be used for learning and tuning. While the training can be performed quickly and is computationally efficient, the combinatorial scaling of the function library with the feature dimension makes this approach currently intractable for a large number of variables [57–59]. In contrast to SINDy, which derives dynamical equations from temporal observations, our task is to discover analytical representations of statistical dependencies from observed system states.

## Novel Contribution

The central innovation of our approach is to use data-driven probabilistic structure to decompose high-dimensional analytical model identification into a tractable collection of local equation discovery problems.

Bayesian networks restrict the interactions within each local model while retaining a coherent global probability distribution. For a polynomial library of fixed maximum total degree *d* and *N* variables, the global library has 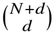 terms; with at most *k* parents per node, the aggregate local library has at most 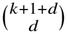 terms. This bound grows linearly in *N* for fixed *k* and *d*, making computational costs light (provided initial BN structure learning and CPT estimation costs are accounted for).

By combining the local structural dependencies between features with sparse regression over a function library, we identify compact analytical representations of conditional probabilities. The resulting functions are more informative than a dependency graph alone: they specify the mathematical form of local statistical relationships and generate explicit hypotheses or “rules” that can be independently tested.

### Learning the Analytical Energy Function

Given a Bayesian network structure, we represent the conditional distribution of each node given its parents, {*X*_*i*_, **Pa**_*i*_}, as independently normalized energy function

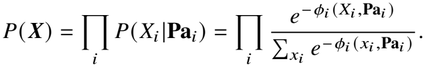

We define each local energy function, *ϕ*_*i*_, as a linear combination of candidate analytical functions:

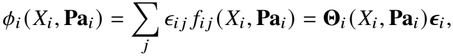

where **Θ**_*i*_ (*X*_*i*_, **Pa**_*i*_) is an over-specified function library,

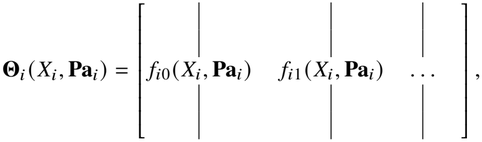

and ***ϵ***_*i*_ is the corresponding parameter vector. The rows of **Θ**_*i*_ are defined by the joint state space of {*X*_*i*_, **Pa**_*i*_}, and each column corresponds to a candidate analytical function.

For every node *i*, we learn ***ϵ***_*i*_ by minimizing the KL divergence between the target conditional probability, *P*(*X*_*i*_ | **Pa**_*i*_), and the learned analytical representation:

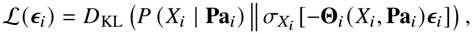

where 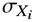 denotes the softmax applied over the states of *X*_*i*_ for each fixed parent configuration. Sparse regression constraints, such as *ℓ*_0_ thresholding, *ℓ*_1_ LASSO, and *ℓ*_2_ ridge regularization, can be included in order to control the sparsity and magnitude of ***ϵ***_*i*_ (SI Appendix 1). The resulting sparse parameter vector selects a parsimonious analytical representation of each local energy function describing the statistical behavior of the data. Parent-only additive functions cancel in softmax; we remove them and reduce redundancy in the candidate library (SI Appendix 1.A-1.B), thus restricting nonidentifiability.

### Relationship to Statistical Mechanics

Since BNs assign a probability to every configuration, they are naturally connected to statistical mechanics. We define an effective energy proportional to the surprisal associated with observing a given state:

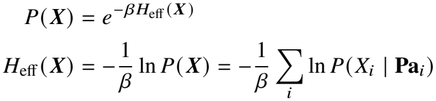

In this normalized energy convention, the representation has a partition function of unity, Z = 1, and therefore a global free energy of zero:

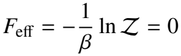

If *H*_eff_ is interpreted as the generating Hamiltonian, the distribution learned by the BN is an equilibrium Gibbs distribution with respect to *H*_eff_. Consequently, the global entropy and mean effective energy satisfy

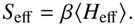

Replacing the conditional probabilities with the learned normalized energy potentials gives

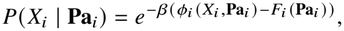

where

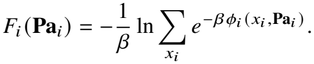

The global entropy can then be decomposed (SI Appendix 2) into averages of the local node-level quantities:

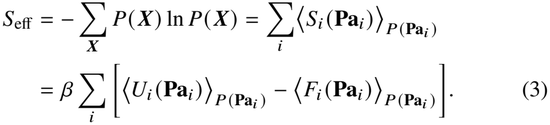

Here,

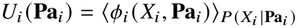

and

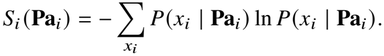

A fixed parent configuration for node *i* defines a conditional distribution over *X*_*i*_ and its corresponding local entropy, *S*_*i*_(**Pa**_*i*_). The outer average weights this local entropy by the probability of observing each parent configuration. The same decomposition expresses the mean effective energy in terms of the learned local mean energies, *U*_*i*_, and the local free-energy corrections, *F*_*i*_, that normalize each conditional distribution.

## Results

Our procedure takes as input a BN and an associated dataset and learns smooth, analytical energy potentials that capture local statistical properties of the data. These potentials and their normalization terms yield thermodynamic analogues to entropy, free energy, and internal energy at multiple scales: individual microstates, nodes after averaging over parent configuration, and systems level after summing over nodes.

Because the method requires only a BN and its associated data, it is not restricted to a particular discipline. We demonstrate its capabilities in four settings. First, as a proof of principle, we consider a fully specified system in which data are sampled from a distribution defined by a prespecified BN and known analytical local energy potentials. Second, we apply the method to a simulated physical system, the four-state clock model with random interactions. Third, we analyze high-dimensional single-cell RNA-sequencing (scRNA-seq) data from healthy human hematopoiesis [60]. Finally, we examine clinical and biomedical data from the National Health and Nutrition Examination Survey (NHANES) [61].

For the scRNA-seq application, we calculate the uncorrected analytical potential scores of all cells to construct a landscape of hematopoietic development. We also compute variable-level thermodynamic analogues to rank genes without requiring a reference cell population or pairwise comparison. For the NHANES application, we identify a compact clinically recognizable analytical relationship among metabolic markers. The variables and qualitative functional form are consistent with established metabolic indices, including the triglyceride-to-HDL cholesterol ratio and SPISE.

### Direct Sampling

We begin by defining a random directed acyclic graph (DAG), *G*, with *N* ∈ {10, 20, …, 60} nodes, each representing a discrete variable with three possible states. We then randomly select between two and four analytical functions from the predefined function library, *f*_*ij*_(*X*_*i*_, **Pa**_*i*_), to construct the local energy potential for each node *i*. We exponentiate and normalize the resulting potential to obtain the corresponding CPT. Using these CPTs, we generate synthetic data [33] by sampling the root nodes and traversing the graph in topological order to sample each subsequent node conditional on its parents. For each graph, we generate *S* ∈ {1000, 4000, …, 21000} samples. Using the known graph structure *G*, we estimate one CPT for each node from the empirical frequencies in the synthetic data and apply the two-phase training procedure (SI Appendix 1.C).

The performance metrics evaluate the procedure’s ability to recover the correct analytical functions, estimate their parameters, and reconstruct the CPTs (Fig. 3). We evaluate CPT reconstruction using KL divergence between the learned analytical representations and the analytical ground-truth CPTs. Finally, we evaluate recovery of the true analytical functions using a normalized confusion matrix that compares the true and learned parameter vectors. True positives are ground-truth functions that are correctly identified; false negatives are ground-truth functions that are incorrectly masked out; true negatives are functions absent from the ground truth that are correctly masked; and false positives are functions absent from the ground truth that are incorrectly identified as contributors.

**Figure 1.**
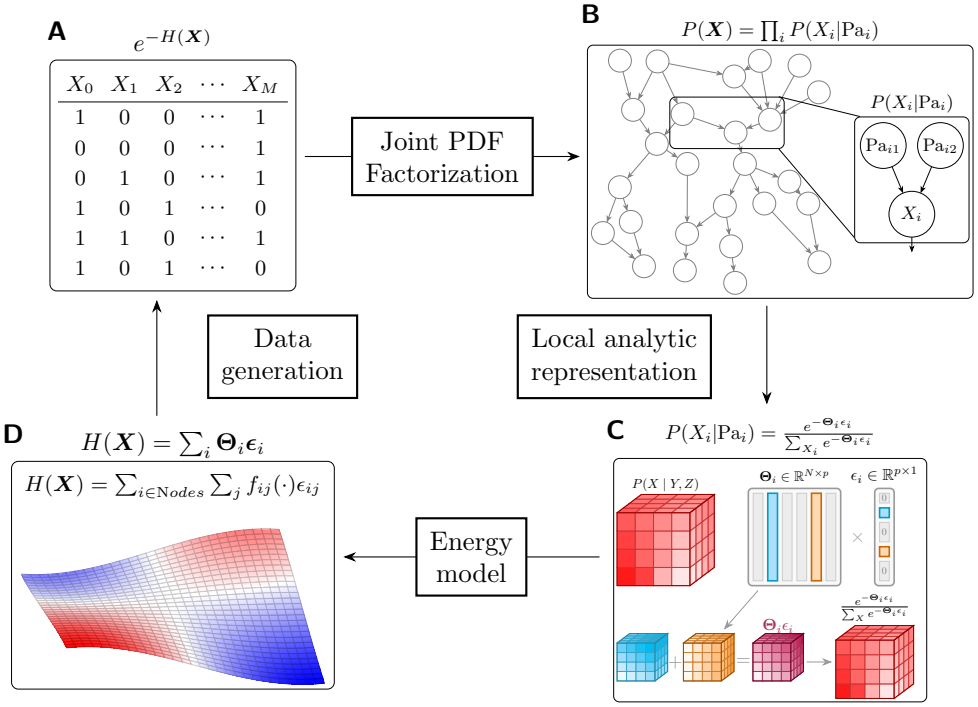
Summary of the analytical energy-modeling procedure. (A) State-space samples drawn from the Boltzmann-Gibbs distribution. (B) Factorization of the joint probability distribution into local conditional probabilities using a Bayesian network. (C) Sparse identification of an analytical energy representation for each local conditional probability. (D) Construction of the uncorrected analytical potential by summing the identified local energy functions; conditional normalization terms are required for probability-commensurate effective energy (see Relaionship to Statistical Mechanics).

**Figure 2.**
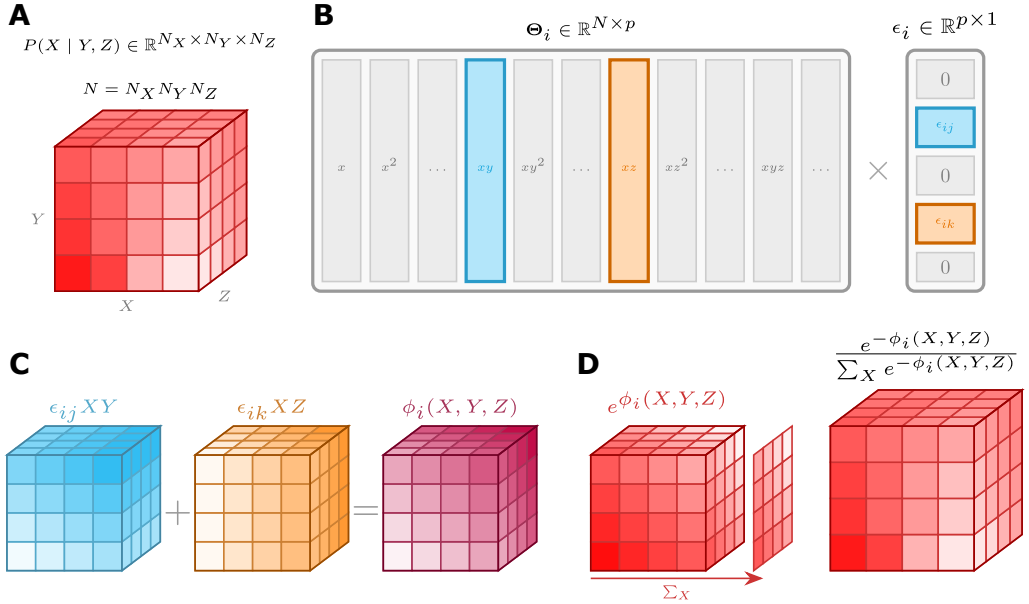
Summary of the local analytical learning procedure for a conditional probability tables (CPTs). (A) The local CPT is represented as a multidimensional tensor with *N* entries corresponding to the joint state space of node *i* and its parents. (B) The over-specified function library, **Θ**_*i*_ ∈ ℝ^*N*×*p*^, contains *N* rows corresponding to the joint state space and *p* columns corresponding to candidate analytical functions. The sparse parameter vector, ***ϵ***_*i*_ ∈ ℝ^*p*^, selects a subset of functions in the library. (C) The selected functions and their learned coefficients are summed to construct the local energy function, *ϕ*_*i*_ = **Θ**_*i*_ ***ϵ***_*i*_. (D) Applying the softmax over the states of node *i* for each fixed parent configuration yields the analytical representation of the CPT.

**Figure 3.**
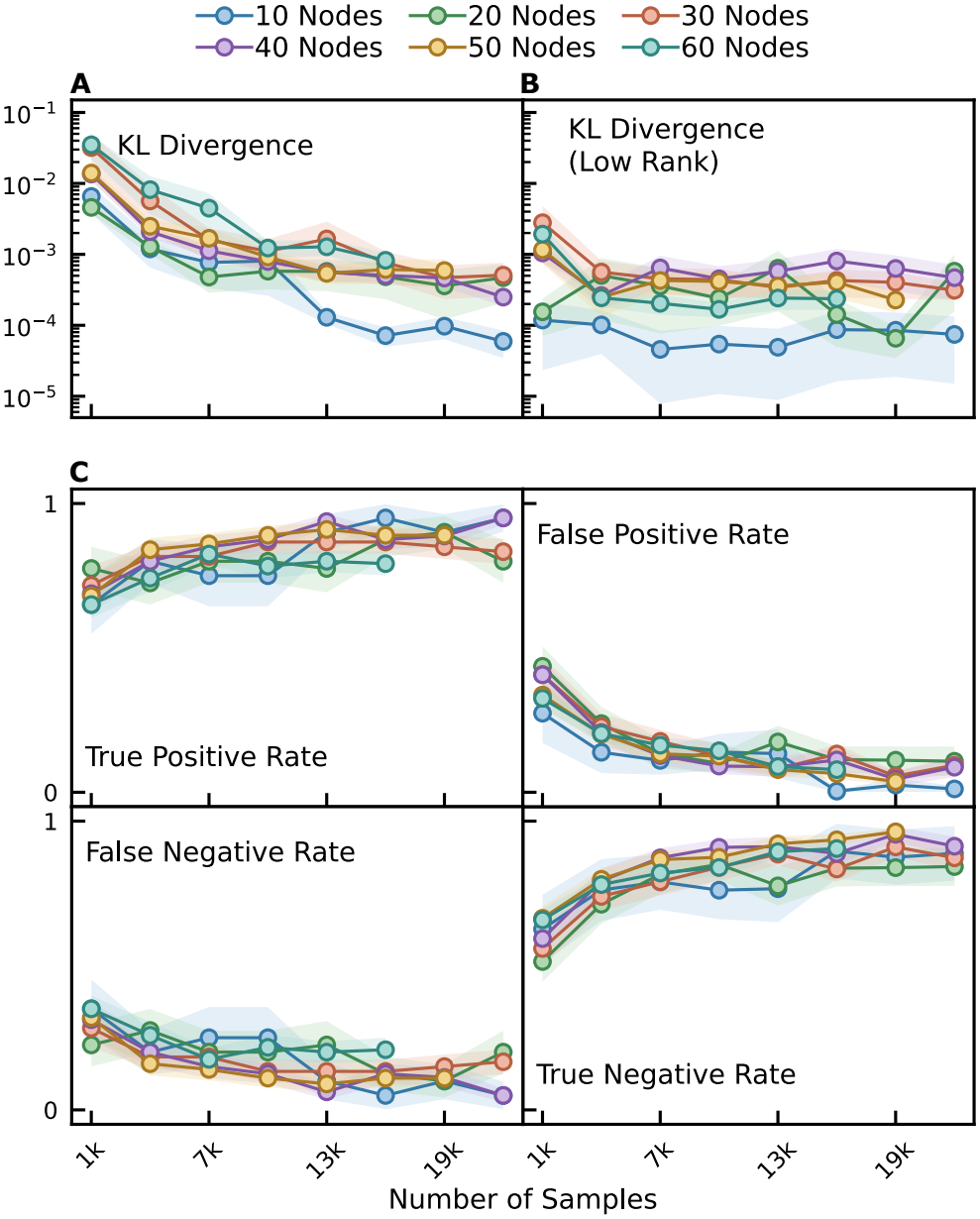
Performance of the procedure in the direct-sampling experiment across graph sizes and sample sizes. (A) Mean KL divergence across all nodes between the learned analytical CPT representations and the analytical ground-truth CPTs. (B) Mean KL divergence across all nodes between the low-rank CPT representations described in Ref. [47] and the analytical ground-truth CPTs. (C) Normalized confusion-matrix metrics for identification of the ground-truth analytical functions: true-positive rate, false-positive rate, false-negative rate, and true-negative rate. Shaded areas indicate SEM.

Across network sizes, larger sample sizes generally improve recovery of ground-truth functions and coefficients and reduce CPT reconstruction error (Fig. 3). At larger sample sizes, analytical representations achieve reconstruction errors comparable to or lower than those of the low-rank comparator. These experiments establish recovery under matched conditions (known graph; generating functions included in the candidate library).

### Clock Model

We next consider the four-state clock model of spins on a two-dimensional lattice. This model generalizes the binary Ising model by allowing the spin at each lattice site *i* to take one of four discrete orientations:

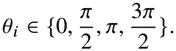

Each site interacts with its four nearest neighbors to the *North, East, South*, and *West*, which contribute to the local interaction energy

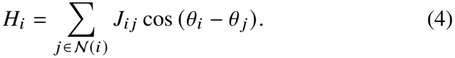

Here, *J*_*ij*_ = *J*_*ji*_ is the interaction strength between neighboring sites *i* and *j*, and *N*(*i*) denotes the set of nearest neighbors of site *i*. The total Hamiltonian is

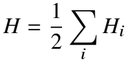

where the 1/2 accounts for double-counting pairwise interactions.

For the clock-model experiments, we fix the interactions by drawing *J*_*ij*_ ~ *N* (0, 1), generate samples, and apply the equation-recovery procedure to the resulting data. We consider two sampling scenarios. In the first, we impose directionality constraints during both data generation and equation recovery. In the second, we remove these constraints during data generation, but reimpose them during equation recovery. We refer to the first scenario as the DAG-constrained model and the second as the Markov random field (MRF) model.

In the DAG-constrained model, the directions of the spin interactions follow a predetermined structure: each site depends only on the *north* and *west* neighbors, thus defining a modified Hamiltonian (Eq. 5). Sampling begins at the northwesternmost site and proceeds through the lattice, with each sampled spin influencing its east and south neighbors. Under this directionality constraint, the parent set of node *i* is **Pa**_*i*_ = {*north*_*i*_, *west*_*i*_}, and the local energies are

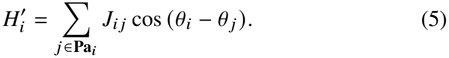

The corresponding ancestral sampled joint distribution is defined by locally normalized conditional probabilities:

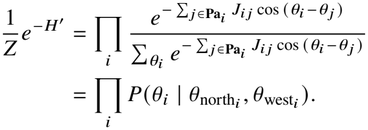

Using the same direct-sampling procedure described above, we test whether the method can recover the analytical form and parameters of the model from the sampled data (Fig. 4).

**Figure 4.**
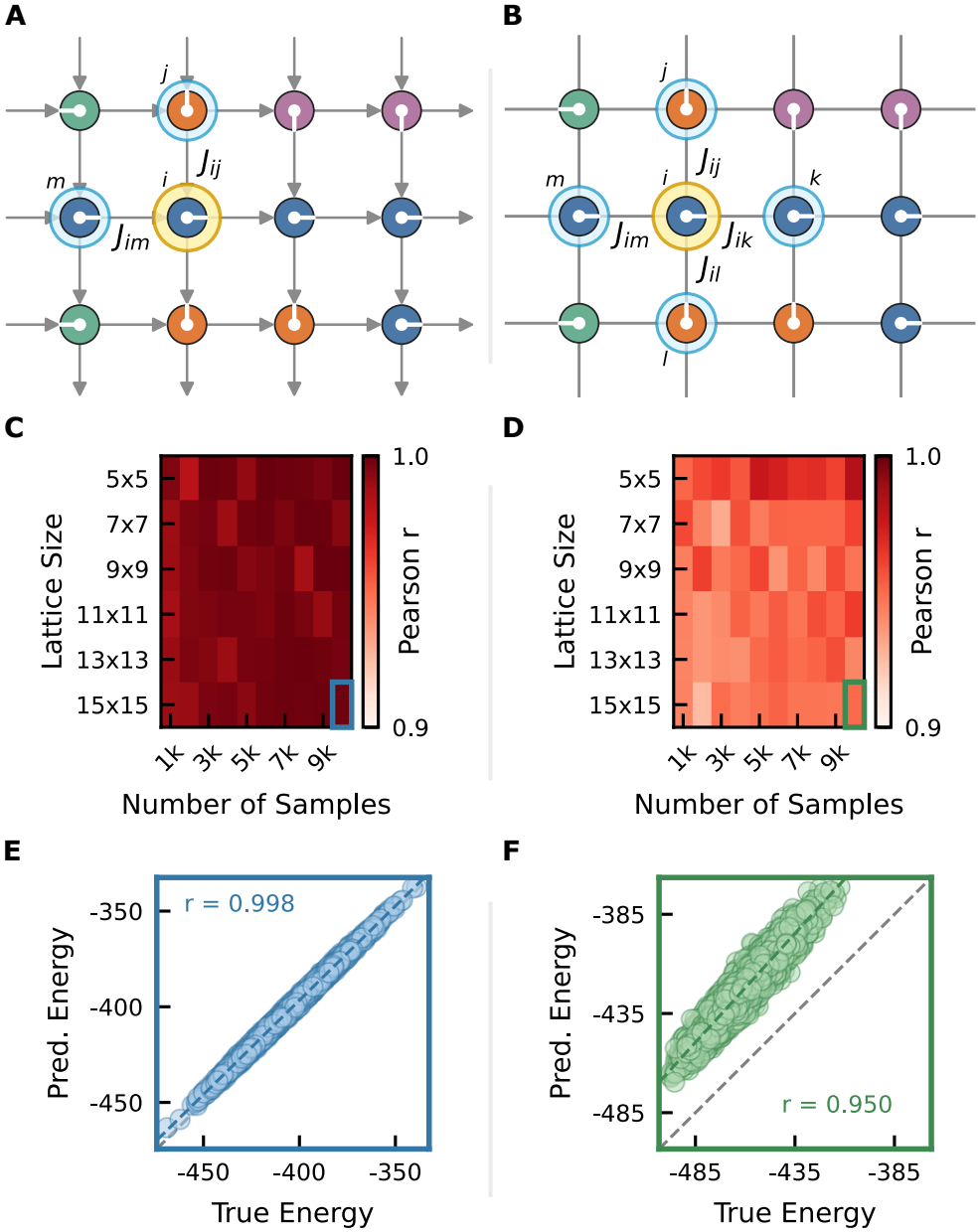
Recovery of the four-state clock model under matched and misspecified dependency structures. (A,C,E) DAG-constrained model. (B,D,F) Markov random field (MRF) model. (A) Directed lattice structure in which each spin depends on its available *north* and *west* neighbors. (B) Undirected lattice structure used to generate samples, in which each spin interacts with its available *north, east, south*, and *west* neighbors. During equation recovery, the *north* and *west* neighbors are assigned as parents to impose a directed BN structure. (C) *DAG*: Pearson r correlation between true and recovered energies across lattice sizes and sample sizes. (D) *MRF*: Pearson r correlation between true and recovered energies across lattice sizes and sample sizes. (E) *DAG*: Comparison of the true and recovered energies for the 15×15 lattice with 10000 samples. (F) *MRF*: Comparison of the true and recovered energies for the 15×15 lattice with 10000 samples. The recovered MRF energies remain strongly correlated with the true energies but exhibit systematic deviation under dependency-structure misspecification and potentially different energy normalization conventions.

For the MRF model, we use the undirected pairwise Hamiltonian (Eq. 4) and a different data-generation procedure. Starting from a random initial state, we perform Gibbs sampling until equilibration and then retain a single lattice configuration. We repeat this procedure for *S* ∈ {1000, 2000, …, 10000} independent samples. During equation recovery, we impose directionality on the lattice by specifying the available *north* and *west* neighbors of each spin as its parents and then apply the learning procedure to the resulting estimated CPTs. Thus, the model used for equation recovery is deliberately incomplete relative to the model that generated the data, allowing us to evaluate what the procedure can recover under model misspecification.

For the DAG-constrained model, the procedure accurately reconstructs the form and parameters of the Hamiltonian and the generating energy scores (Pearson *r* = 0.998 in the 15 × 15 example).. For the MRF model, the recovered energy remains strongly correlated (Pearson *r* = 0.950 in the 15 × 15 example) with the true energy despite the deliberately incomplete recovery model. Fig. 4 shows performance across a range of lattice sizes and sample sizes. As expected, recovery is more accurate when the model used for equation recovery matches the data-generating model. The systematic deviation in the MRF example (r=0.950) reflects approximation by the restricted directed model and potentially different energy normalization conventions.

### Analytical energy landscape of human hematopoiesis

Energy-based descriptions have a long history in biology. In evolutionary systems, the stationary distribution of genotypes under selection and genetic drift can be expressed in a Boltzmann-like form, with fitness playing the role analogous to energy [62]. In developmental biology, Waddington’s epigenetic landscape has been formalized through potential functions derived from the steady-state probability distribution of cellular states, *U* = − ln *P* [63]. Related approaches have been applied to transcriptomic state spaces in leukemia development [64], while single-cell measurements have enabled the inference of developmental landscapes and dynamics from observed distributions of gene expression [65]. These approaches characterize the relative probability of cellular states but do not explicitly resolve how the statistical dependencies among genes contribute to the resulting landscape. Conversely, gene regulatory network approaches [66], including Bayesian networks [67], identify dependencies among genes without connecting these relationships to a global energy representation.

Here, we apply our framework to describe single-cell RNA-sequencing (scRNA-seq) data from healthy human hematopoiesis [60], comprising approximately 263,000 cells and 372 genes. By combining the dependency structure of a Bayesian network with sparse analytical representations of local conditional probabilities, we construct an energy landscape that links the distribution of cellular states to gene-specific statistical relationships. We examine the resulting model at three levels: the global distribution of cellular states, the contributions of individual genes to thermodynamic analogues, and the influence of parent genes on their children. This analysis treats the observed cell population as a stationary distribution and does not require an explicit dynamical model of hematopoietic development.

We first construct the analytical energy landscape by summing the learned local energy potentials,

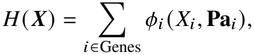

where *ϕ*_*i*_ is the analytical energy contribution of gene *i*. Evaluating *H*(***X***) for each cell provides a scalar representation of its transcriptomic state (Fig. 5B). The resulting landscape exhibits regions of relatively low analytical potential associated with hematopoietic stem cells and several terminally differentiated populations. Unlike a landscape constructed solely from cellular density, this representation explicitly incorporates the statistical dependencies among genes through the learned local energy functions. Because *H*(***X***) excludes the conditional normalization terms, it represents the uncorrected analytical potential rather than the negative log-probability of each cellular state.

**Figure 5.**
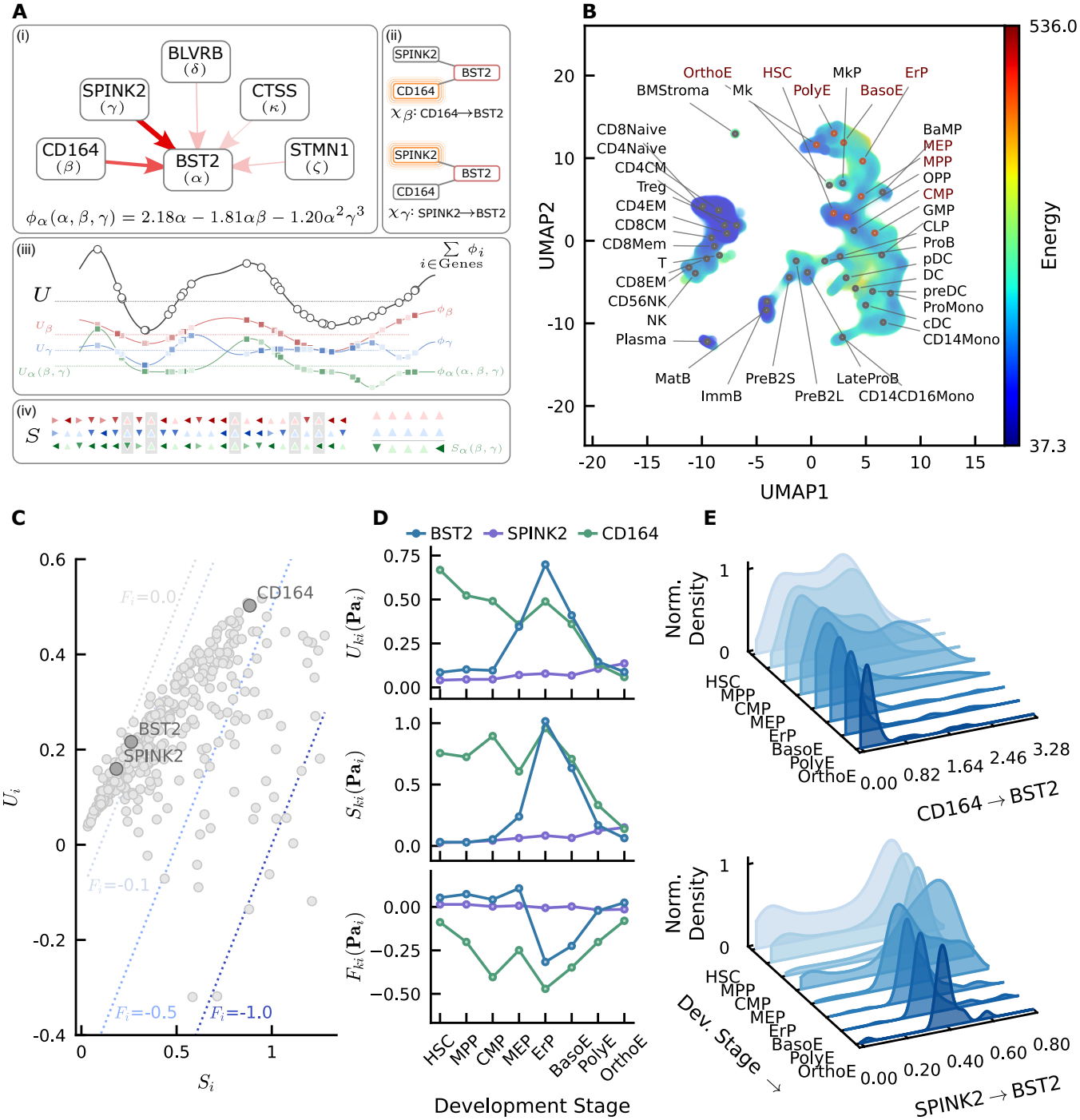
Analytical energy landscape, thermodynamic analogues, and gene-to-gene influence inferred from human hematopoeitic scRNA-seq data. (A) Schematic of the analytical framework. (*i*) Bayesian network (BN) dependencies between *BST2. CD164, SPINK2, BLVRB, CTSS, STMN1*, together with the recovered analytical energy function for *BST2*. (*ii*) Gene-to-gene influence is quantified by the sensitivity of a gene’s conditional expectation to changes in its parent variables. (*iii*) The global analytical energy landscape and mean internal energy, *U*, are decomposed into gene-specific contributions. (*iv*) Population-level expression heterogeneity is decomposed into gene-specific conditional entropies, accounting for the configurations of their identified parents. (B) Analytical energy landscape, *H*(***X***) = ∑_*i*∈Genes_ *ϕ*_*i*_ (*X*_*i*_, **pa**_*i*_), evaluated across hematopoietic cell populations. The landscape incorporates the learned statistical dependencies among genes through their local energy functions. (C) Gene-specific thermodynamic analogues across the complete cell population. Mean internal energy, *U*_*i*_, and entropy, *S*_*i*_, are averaged over the joint configurations of each gene’s parents, with free energy given by *F*_*i*_ = *U*_*i*_ − *TS*_*i*_. (D) Developmental variation in the thermodynamic quantities of *BST2, CD164*, and *SPINK2* across erythroid cell populations: (*top*) mean internal energy, (*middle*) conditional entropy, and (*bottom*) free energy. (E) State-dependent gene-to-gene influence across erythroid developmental stages: (*top*) influence of *CD164* on *BST2*; (*bottom*) influence of *SPINK2* on *BST2*. Influence is evaluated from the recovered analytical functions at the observed expression configurations of *BST2, CD164, SPINK2* within each developmental population.

The local analytical functions also allow us to characterize the contribution of individual genes to the system-level energy representation. For each gene, we compute thermodynamic analogues of mean internal energy, entropy and free energy from its learned conditional distribution (Eq. 3, Table 1). Mean internal energy, *U*_*i*_, characterizes the average local energy potential associated with the gene’s expression relative to its parents, whereas entropy, *S*_*i*_, quantifies the heterogeneity of its conditional expression distribution. The corresponding free energy, *F*_*i*_ = *U*_*i*_ − *TS*_*i*_, combines these contributions, with *T* = 1 in the adopted energy convention. Averaging over parent configurations provides gene-specific quantities that can be compared across complete cell populations (Fig. 5C). These quantities provide a reference-free characterization of local statistical relationships, allowing genes to be ranked without selecting a particular cell population or performing pairwise differential-expression comparisons.

**Table 1.** Thermodynamic analogues of gene expression. The analytical framework characterizes gene expression in terms of energetic cost, expression flexibility, and their balance. Quantities are defined globally, for individual genes conditioned on their parents, and within specific cell-type populations. (see SI Appendix 3).

| Quantity | Symbol | Description |
|---|---|---|
| Mean Internal Energy | *U*, *U*<sub>*i*</sub>(**Pa**<sub>*i*</sub>)<br>*U*<sub>*k*</sub>, *U*<sub>*ki*</sub>(**Pa**<sub>*i*</sub>) | Average energetic cost of gene expression relative to its parents, across the entire population or within a spe-cific cell type, *k*. |
| Entropy | *S*, *S*<sub>*i*</sub>(**Pa**<sub>*i*</sub>)<br>*S*<sub>*k*</sub>, *S*<sub>*ki*</sub>(**Pa**<sub>*i*</sub>) | Flexibility of gene expres-sion given the configuration of its parents, reflecting the diversity of accessible ex-pression states. |
| Free Energy | *F*, *F*<sub>*i*</sub>(**Pa**<sub>*i*</sub>)<br>*F*<sub>*k*</sub>, *F*<sub>*ki*</sub>(**Pa**<sub>*i*</sub>) | Balance between the ener-getic cost and flexibility of gene expression, characteriz-ing the effective cost of its conditional expression dis-tribution. |

We further evaluate these quantities within annotated developmental cell populations to examine how local statistical relationships vary across hematopoietic differentiation (SI Appendix 3). As an example, we focus on the erythroid development and the gene *BST2*, whose learned BN parents include *SPINK2, CD164, BLVRB, CTSS, STMN1* (Fig. 5A.i). Sparse regression retains the dominant analytical contributions associated with *SPINK2* and *CD164*, while the additional dependencies contribute substantially weaker terms that are removed during sparsification. Both *SPINK2* and *CD164* are associated with early hematopoietic populations: *SPINK2* is expressed in hematopoietic stem and progenitor cells and has been implicated in protease-mediated interactions within the bone marrow niche [68], whereas *CD164* is expressed in primitive hematopoietic progenitors and erythroid populations, with expression declining during terminal erythroid differentiation [69]. *BST2* itself has been implicated in hematopoietic stem-cell activation through ERK signaling [70]. Although direct regulatory interactions among these genes have not been established, their known hematopoietic functions provide biological context for the recovered analytical relationship.

Across the erythroid developmental trajectory, *BST2* exhibits a pronounced increase in mean internal energy during the erythroid progenitor (ErP) stage (Fig. 5D). This increase indicates that the observed BST2 expression states incur a higher analytical potential relative to the configurations of *SPINK2* and *CD164* represented by the learned model. The increase coincides with a maximum in conditional entropy, indicating greater heterogeneity in *BST2* expression relative to its parents. Both quantities subsequently decrease toward terminal erythroid differentiation, suggesting a transition from a heterogeneous conditional expression distribution to a more restricted one. The corresponding free-energy profile reflects the balance between these changes in mean local energy and conditional entropy.

Beyond characterizing local energy and entropy, the explicit analytical functions allow us to quantify the sensitivity of a gene’s expected expression to changes in its parents. This gene-to-gene influence, known as the susceptibility, is defined through the derivative of the conditional expectation with respect to a parent variable (SI Appendix 4). Unlike correlation-based measures, this quantity depends on the recovered non-linear functional relationship and can vary across the observed expression configurations. We evaluate the influence of *CD164* and *SPINK2* on *BST2* across erythroid developmental stages (Fig. 5E).

Both parent genes exhibit heterogeneous influence distributions in early hematopoietic populations, indicating that the sensitivity of *BST2* to its parents depends on their expression configurations. The distributions change substantially during differentiation, with a reduction in influence between the megakaryocyte-erythroid progenitor (MEP) and ErP stages. For *SPINK2*, the recovered higher-order nonlinear terms produce nonzero sensitivity even at low *SPINK2* expression levels in later erythroid populations, including ErP, BasoE, PolyE, and OrthoE. These results illustrate how sparse analytical representations provide information beyond the presence of absence of a statistical dependency: they specify how the strength of a local relationship varies across gene-expression states.

These analyses demonstrate how the learned analytical energy representation connects global cellular-state landscapes with gene-specific statistical relationships. The same model provides a scalar potential for individual cells, thermodynamic analogues that characterize conditional expression distributions, and explicit functions for evaluating gene-to-gene influence. Although these quantities do not establish causal regulatory interactions or developmental dynamics, they provide interpretable, testable descriptions of the statistical organization of human hematopoiesis.

### NHANES 1999-2018: discovery of a clinically interpretable relationship

A central challenge in clinical and epidemiological research is to discover (i) the informative compact sets of routinely collected variables and (ii) their interactions, rather than solely predict a prespecified outcome or endpoint from measured features. Our approach addresses both questions in a single unsupervised framework. A BN provides a sparse dependency map among small groups of variables and, under appropriate assumptions or experimental interventions, may support causal interpretations. The additional sparse-regression step yields an interpretable expression describing how each node relates statistically to its parents. Conventional regression can estimate nonlinear multivariate relationships but typically starts from a prespecified model structure (independent/dependent variables, confounders); deep learning can detect complex patterns but does not routinely return an explicit equation. Here the dependency structure identifies the local variables, and sparse regression selects the functional form, yielding a compact equation and a conditional probability model that can be evaluated, modified, and independently validated. In metabolic health, the triglyceride-to-HDL cholesterol ratio, *T*/*C*, is an established cardiometabolic marker [71, 72]. The Single Point Insulin Sensitivity Estimator (SPISE) extends this relationship by incorporating body mass index (BMI), *B*, to estimate insulin sensitivity [73]:

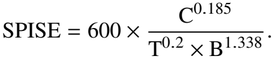

We applied our full pipeline to data from the National Health and Nutrition Examination Survey (NHANES) collected between 1999 and 2018 [61], using approximately 8,000 participants and 22 variables (SI Appendix 5.B). Without prespecifying either this three-variable relationship or insulin sensitivity as a prediction target, the BN reconstruction identified *B* and *C* as parents of *T*, and sparse regression identified the following local energy function:

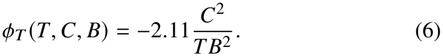

Because *ϕ*_*T*_ is an energy contribution rather than a clinical index, its sign and magnitude should not be interpreted directly as an insulin-sensitivity score or a cardiometabolic health metric. Unlike SPISE, which was developed to estimate insulin sensitivity, our analytical expression was derived directly from the observed conditional distribution of *T* given *C* and *B*. Nevertheless, the sign-reversed potential and SPISE involve the same three variables with qualitatively similar multiplicative dependence: *C* in the numerator and *T* and *B* in the denominator, although their exponents differ. The learned expression uses transformed, discretized model coordinates (SI Appendix 1.B), and is not a validated clinical score. Fig. 6 shows the learned local energy, *ϕ*_*T*_; the conditional free-energy correction, *F*_*T*_; and their difference, − ln *P*(*T* | *C, B*) = *ϕ*_*T*_ (*T, C, B*) − *F*_*T*_ (*C, B*).

**Figure 6.**
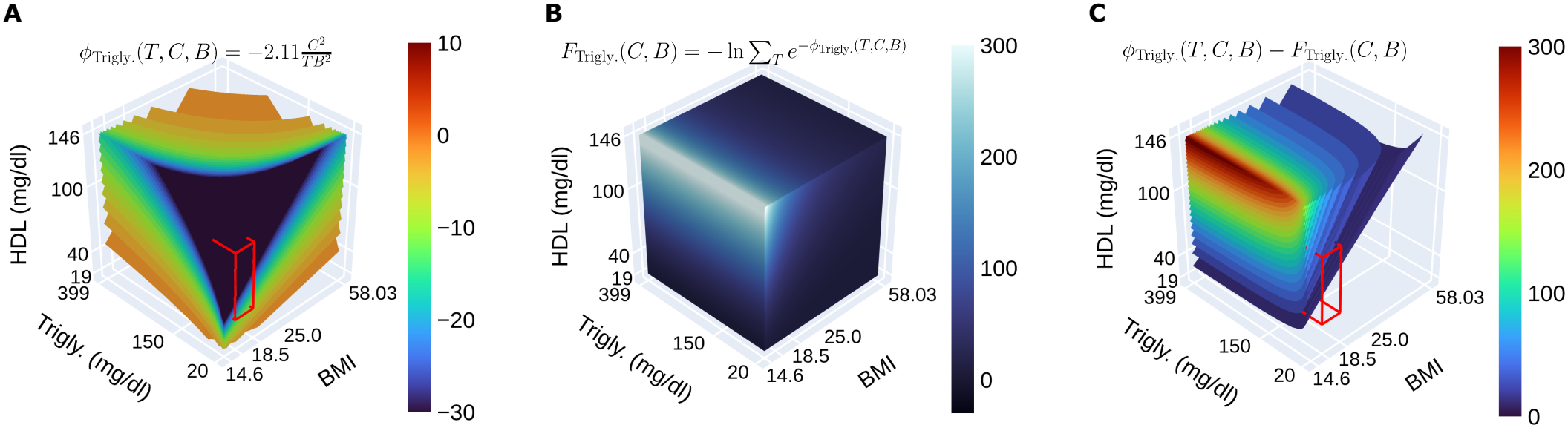
Energy representation of the three-variable relationship among triglycerides, HDL-C, and BMI identified by the BN. (A) Learned local energy function for triglycerides, *ϕ*_*T*_(*T, C, B*). (B) Conditional normalization term, *F*_*T*_ (*C, B*), as a function of only the parents. (C) Corrected local energy corresponding to the negative log-conditional probability, − ln (*P*(*T* | *C, B*)) = *ϕ*_*T*_ (*T, C, B*) − *F*_*T*_ (*C, B*). Clinical reference ranges are displayed in red; correspondence between clinical units and model coordinates is defined in SI Appendix 1.B.

The practical deliverable here is not simply a ranked list of associated variables, but rather a testable equation and a normalized probability distribution over triglyceride categories at given HDL-C and BMI values. For positive model coordinates and two triglyceride states *T*_1_ < *T*_2_, Eq. 6 implies that the log probability ratio is 2.11 (*C*/*B*)^2^ (1/*T*_1_ – 1/*T*_2_) in model coordinates. Thus, a higher HDL-C-to-BMI ratio favours the lower triglyceride state relative to the higher one. This provides an explicit, auditable hypothesis for group comparisons and subsequent clinical validation. Unlike with an equally “readable” LLM-generated formula, the terms and coefficients are fitted to conditional distributions observed in the data; this fit is quantifiable and auditable. The result is a viable candidate multivariable index, biomarker, or hypothesis (but, at this stage, not a validated risk score or causal effect).

### Stability and Sensitivity

We performed two complementary tests to assess the stability and sensitivity of the results. First, we assessed the sensitivity of the scRNA-seq results to a substantial shift in the training distribution. We removed all cells in the B-cell developmental trajectory beyond the common lymphoid progenitor (CLP) from the training dataset and repeated the entire pipeline (SI Appendix 5.A, Fig. S1). We then applied the learned analytical model to all cells, including the excluded cells. Despite having been trained without these developmental stages, the model assigned energies to the excluded cells and reproduced the excluded energy values well (Pearson r=0.98). This leave-out experiment demonstrates that the learned analytical functions can be evaluated on excluded developmental states and that the principal trends are not determined solely by the inclusion of those states during training. We further evaluated the stability of the presented analytical expression for *BST2*, but performing 100 runs of the sparse regression and identifying these three terms in every run. In a few situations, other terms were included increasing the complexity of the model with minimal decrease in the loss.

Second, we evaluated the stability of the NHANES expression across random parameter initializations and changes in the regularization strengths. For each of three combinations of the *ℓ*_0_ thresholding and *ℓ*_1_ LASSO hyperparameters, we repeated sparse-regression training 100 times from randomly initialized parameter vectors while holding the library of 28 candidate functions fixed (SI Appendix 6, Fig. S4). Across these conditions, the function reported in Eq. 6 was recovered frequently. Among runs that converged to a single function, those that converged to Eq. 6 produced the lowest final KL divergences. These results indicate that the reported NHANES expression is a stable, recurrent, parsimonious solution within the specified function library and tested regularization settings.

## Discussion

In this work, we present a framework for high-dimensional analytical model discovery that combines the local factorization of a joint probability distribution provided by a Bayesian network with sparse regression over a library of candidate analytical functions. For each node, the procedure identifies a parsimonious analytical representation of the local energy potential relating the node to its parents. Because the BN factorization follows the chain rule of probability, the normalized local representations combine to approximate the global joint probability distribution according to the BN factorization. The resulting local potentials can be examined individually or summed with the normalization corrections to define a probability-consistent analytical energy model of the system.

We evaluated the procedure in four settings with varying levels of complexity and model specification. In the direct-sampling experiment, the underlying BN, analytical functions, and parameters were known, allowing us to evaluate function identification, parameter estimation, and CPT reconstruction against ground truth. The four-state clock model then tested the procedure in a physical system with local pairwise interactions. Recovery was most accurate when the directed model used during equation recovery matched the data-generating process, but the learned energies remained strongly correlated with the true energies when an MRF-generated distribution was approximated by a directed BN. Together, these controlled experiments show that the procedure can recover known analytical relationships while also remaining informative under model misspecification.

The biological and clinical applications demonstrate how the same framework can be used when the underlying analytical model is unknown. For the scRNA-seq data, the learned functions assign an analytical energy potential to each cell and provide gene-specific thermodynamic analogues that characterize the cost and flexibility of gene expression relative to its parents. These quantities connect the global hematopoietic landscape to local statistical dependencies, allowing their contributions to be examined across developmental populations. In particular, the recovered analytical relationship among *BST2, CD164*, and *SPINK2* reveals changes in the local energy, conditional entropy, and gene-to-gene influence of BST2 along erythroid differentiation. Although these relationships do not establish direct regulatory interactions, their explicit analytical forms provide testable hypotheses about the organization of gene expression across hematopoietic development. For the NHANES data, the procedure identified a sparse three-variable relationship among triglycerides, HDL cholesterol, and BMI without prespecifying either this variable grouping or insulin sensitivity as a prediction target, demonstrating the value of functional-form discovery that yields a compact, independently testable clinical hypothesis rather than a prediction or a feature selection/ranking alone.

The method is data- and system-agnostic, but the learned expressions depend on several modeling choices. The BN structure determines which local variable relationships can be considered, and errors or nonidentifiability in that structure propagate to the recovered analytical functions. The function library constrains the forms that can be identified, while the regularization strengths control the balance between CPT reconstruction and parsimony. For discrete data, the binning strategy and the numerical values assigned to each bin also affect the function library and the resulting expressions. The recovered functions should therefore be interpreted as sparse analytical representations within the specified BN structure, variable mapping, and candidate library rather than as uniquely identified physical or biological laws.

The added value of analytical functionalization relative to a conventional CPT-based BN is the explicit functional form and sharing of parameters across parent configurations, while retaining all BN capabilities and advantages, such as incorporating expert knowledge. More broadly, the explicit analytical form representation distinguishes the procedure from black-box machine-learning models: high-dimensional models can learn patterns useful for prediction or generation, but their learned representations do not necessarily reveal the relationships underlying the data. In our framework, expert knowledge enters explicitly through variable selection, discretization, BN constraints, and function-library design. These choices are transparent and can be altered, tested, and compared. The resulting model is therefore not assumption-free, but its assumptions and analytical relationships are directly inspectable.

Several extensions follow from the current framework. First, the candidate library could be expanded or constructed adaptively using symbolic regression, dimensional analysis, or domain-specific constraints. Second, uncertainty in the BN structure could be propagated through equation recovery by learning analytical functions across an ensemble of plausible graphs rather than conditioning on a single DAG. Third, continuous conditional densities could replace CPTs, avoiding information loss from discretization while preserving local normalization. Finally, bootstrapping, posterior sampling, or stability selection could quantify uncertainty in the selected functions and their parameters. These developments would improve the scalability and reliability of the procedure while preserving its interpretability.

By combining probabilistic graphical structure with sparse analytical model identification, our procedure makes high-dimensional equation discovery computationally feasible when local dependency structures remain sparse, which is often the case in biological and clinical systems. Its primary output is not only a reconstruction of the observed probability distribution but also a set of explicit, testable local expressions that can be evaluated, challenged, and refined through human-expert-in-the-loop iterations, independent data, and experiment.

## Acknowledgments

This work was supported by the NIH NLM R01LM013876 grant, the Dr. Susumu Ohno Chair in Theoretical Biology, the Susumu Ohno Distinguished Investigator Fellowship, and the NVIDIA Academic Grant Program.

