## Supplemental Information for "Probabilistic decomposition enables analytical model discovery in high-dimensional systems"

**Grady Kestler.**
**E-mail:gkestler@coh.org**


##### This PDF file includes:

Supporting text
Figs. S1 to S4
SI References

### Supporting Information Text

#### 1. Learning the Analytical Energy Function

The full loss function we use incorporates all the hyper parameters.

$$\mathcal{L}(\boldsymbol{\epsilon}_i) = D_{\mathrm{KL}}\left(P\left(X_i \mid \mathbf{Pa}_i\right) \| \sigma_{X_i}(-\boldsymbol{\Theta}_i \boldsymbol{\epsilon}_i\right) + \sum_{j=0}^{2} \lambda_j ||\boldsymbol{\epsilon}_i||_j + \lambda_{\mathrm{logit}} ||\boldsymbol{\Theta}_i \boldsymbol{\epsilon}_i||_2. \qquad [1]$$

The values $j = \{0, 1, 2\}$ correspond to the $\ell_0$ (thresholding), $\ell_1$ (LASSO), and $\ell_2$ (ridge) sparsity constraints, and $\lambda_{\mathrm{logit}}$ prevents the logit values from exploding due to normalization in the softmax, $\sigma_{X_i}(\cdot)$.

**1.A. Function Library Definition.** The conversion from energy function to conditional probability should satisfy the BN structure of the joint factorization. Consider the energy function for node $X_i$ with parents $\mathbf{Pa}_i$

$$P(X_i|\mathbf{Pa}_i)P(\mathbf{Pa}_i) = \frac{e^{-\phi_i(X_i, \mathbf{Pa}_i)}}{\sum_{X_i} e^{-\phi_i(X_i, \mathbf{Pa}_i)}} P(\mathbf{Pa}_i)$$

where the remaining upstream graphical structure defines $P(\mathbf{Pa}_i)$.

The energy formulation on the right hand side is invariant under the following transformation

$$\phi_i(X_i, \mathbf{Pa}_i) \to \phi_i(X_i, \mathbf{Pa}_i) + g(\mathbf{Pa}_i).$$

The normalized conditional distribution is unchanged if the same parent-dependent quantity is added to the energy of every child state. Consequently, the data identify energy differences across child states rather than an absolute local energy. For a reference child state, $x_i^*$, the relevant contribution of a candidate function is therefore

$$f_{ik}(x_i, \mathbf{pa}_i) - f_{ik}(x_i^*, \mathbf{pa}_i)$$

for a fixed parent configuration, $\mathbf{pa}_i$. A function depending only on the parents has zero difference and cannot be identified from the conditional distribution. We therefore restrict the candidate libraries to functions involving the child variable, either alone or jointly with its parents, and exclude parent-only functions. Individual coefficients are uniquely determined within each library when the candidate functions generate distinct, linearly independent child-state differences over the modeled discrete state space. To reduce redundancy among candidate functions, we retain a subset of weakly correlated columns, favoring simpler functions when two columns are highly correlated, as described in SI Appendix 1.B.

**1.B. Data Processing.** Our procedure operates on discrete variables due to the simplicity of CPTs as multi-dimensional tensors, but nothing in the theory prohibits continuous random variables. With discrete variables, it is entirely plausible, and expected, that the columns of $\boldsymbol{\Theta}$ are not linearly independent. Therefore, we reduce redundancy by identifying highly correlated columns and retaining the simpler candidate function from each redundant pair. For example, if two columns are equivalent, $xy = x^3y$ for $x \in \{\pm 1\}$, then we select $xy$ over $x^3y$ due to the simplicity of the function.

The variable domain mapping from discrete bins to real values is subjective and relies on expert knowledge. If $X \in \{-1, 0, 1\}$, discrete binning would produce $X \in \{0, 1, 2\}$, which fundamentally alters the values of the function library. For the scRNA-seq data and the biomedical NHANES data, we normalize nonzero values to lie in $x \in (0, 2)$, with zeros in the scRNA-seq data retained. Each discrete bin is then mapped back to the mean of the samples within each bin edge set. Another alternative is to normalize the columns of the $\boldsymbol{\Theta}_i$ before learning, which is common practice in multinomial logistic regression.

**1.C. Training.** The training is performed in two phases. The first phase employs the $\ell_1$(LASSO), $\ell_2$(ridge), and $\lambda_{logit}$ constraints (see Eq. 1) to determine which parameters in $\boldsymbol{\epsilon}_i$ contribute most to the generation of the conditional probability. In the second phase, we employ $\ell_0$ sequential thresholding to mask parameters in $\boldsymbol{\epsilon}_i$ with small magnitudes. This is performed every $T$ iterations to ensure the model has time to adjust the remaining parameters. Instead of thresholding by the magnitude of the parameters in $\boldsymbol{\epsilon}$, we can also test each parameter to identify only those which decrease the loss upon ablation, albeit with significantly longer training times. We therefore stick to magnitude thresholding for the present examples.

Occasionally, there are zero entries in the CPT, which can be handled in three ways depending on the assumptions made. On one hand, assuming the states with zero entries are indeed low probability (high energy) states, we can apply Laplacian smoothing to the CPT prior to training, which assigns a small probability to those states occurring. Alternatively, we can mask those states from the $D_{\mathrm{KL}}$ loss contribution and learn the analytical representation that best generates the remaining conditional probabilities. Under biased or incomplete sampling, unobserved states need not be truly rare. In these situations, one can remove the entire dimension along the value of the node and learn on the remaining CPT dimensions. Then, apply the learned analytical representation from the remaining dimensions to infer the probabilities of the unobserved state.

#### 2. Relationship to Statistical Mechanics

First, consider the normalization in probability space for a Bayesian network factored joint distribution.

$$P_{\mathrm{BN}}(\boldsymbol{X}) = \prod_i P(X_i \mid \mathbf{Pa}_i) \qquad [\ 2]$$

Every conditional is normalized independently with respect to $X_i$. This is expected with Bayesian networks, which operate primarily in probability space, since probabilities are always normalized by definition. We can define a formal effective measure due to the normalization which fixes the partition function, $\mathcal{Z} = 1$, by construction

$$\begin{aligned}
P_{\mathrm{BN}}^{\mathrm{eq}}(\boldsymbol{X}) &= e^{-\beta H_{\mathrm{eff}}^{\mathrm{eq}}(\boldsymbol{X})} \\
-\ln P_{\mathrm{BN}}^{\mathrm{eq}}(\boldsymbol{X}) &= \beta H_{\mathrm{eff}}^{\mathrm{eq}}(\boldsymbol{X})
\end{aligned}$$

When we express the local conditionals in terms of energy potentials, we find

$$P(X_i \mid \mathbf{Pa}_i) = \frac{e^{-\beta \phi_i(X_i, \mathbf{Pa}_i)}}{\sum_{x_i} e^{-\beta \phi_i(x_i, \mathbf{Pa}_i)}} = \frac{e^{-\beta \phi_i(X_i, \mathbf{Pa}_i)}}{e^{-\beta F_i(\mathbf{Pa}_i)}}$$

where $F_i(\mathbf{Pa}_i) = -\frac{1}{\beta} \ln \sum_{x_i} e^{-\beta \phi_i(x_i, \mathbf{Pa}_i)}$. Plugging this back into the BN factorization in Eq. 2

$$\begin{aligned}
P_{\mathrm{BN}}^{\mathrm{eq}}(\boldsymbol{X}) &= \prod_i \frac{e^{-\beta \phi_i(X_i, \mathbf{Pa}_i)}}{Z_i(\mathbf{Pa}_i)} = \frac{e^{-\beta \sum_i \phi_i(X_i, \mathbf{Pa}_i)}}{\prod_i Z_i(\mathbf{Pa}_i)} \\
-\ln P_{\mathrm{BN}}^{\mathrm{eq}}(\boldsymbol{X}) &= \sum_i \beta \phi_i(X_i, \mathbf{Pa}_i) - \beta F_i(\mathbf{Pa}_i) \\
-\ln P_{\mathrm{BN}}^{\mathrm{eq}}(\boldsymbol{X}) &= \beta H_{\mathrm{eff}}^{\mathrm{eq}}(\boldsymbol{X})
\end{aligned}$$

where $Z_i(\mathbf{Pa}_i) = e^{-\beta F_i(\mathbf{Pa}_i)}$ and we define $H_{\mathrm{eff}}^{\mathrm{eq}}(\boldsymbol{X}) = \sum_i \phi_i(X_i, \mathbf{Pa}_i) - F_i(\mathbf{Pa}_i)$. However, we also recover a set of energy functions, $\phi_i$, and another energy measure, $H(\boldsymbol{X}) = \sum_i \phi_i(X_i, \mathbf{Pa}_i)$, for which there is an associated Boltzmann-Gibbs equilibrium distribution

$$P_{\mathrm{Gibbs}}^{\mathrm{eq}}(\boldsymbol{X}) = \frac{e^{-\beta H(\boldsymbol{X})}}{\mathcal{Z}} = \frac{e^{-\beta \sum_i \phi_i(X_i, \mathbf{Pa}_i)}}{\mathcal{Z}}$$

and $\mathcal{Z} = \sum_{\boldsymbol{X}} e^{-\beta H(\boldsymbol{X})}$ is the global partition function.

We can now probe the relationship between

$$P_{\mathrm{BN}}^{\mathrm{eq}}(\boldsymbol{X}) \stackrel{?}{=} P_{\mathrm{Gibbs}}^{\mathrm{eq}}(\boldsymbol{X})$$

In the expanded form, the numerators are equivalent and are the energy exponentials from the microstate energy, or Hamiltonian, $H(\boldsymbol{X}) = \sum_i \phi_i(X_i, \mathbf{Pa}_i)$

$$\frac{e^{-\beta \sum_i \phi_i(X_i, \mathbf{Pa}_i)}}{\prod_i Z_i(\mathbf{Pa}_i)} \stackrel{?}{=} \frac{e^{-\beta \sum_i \phi_i(X_i, \mathbf{Pa}_i)}}{\mathcal{Z}}$$

The denominators are equal if and only if the product of local partition functions equals the global partition function for all configurations. Then, these specific locally normalized BN factors recover the Gibbs distribution associated with $H$. More generally, the denominator of the left-hand-side varies with the parent configurations. We use the variational free-energy functional for both distributions, where the Gibbs distribution is at equilibrium for $H(X)$ and therefore yields the global free energy relation

$$\begin{aligned}
F[P_{\mathrm{Gibbs}}^{\mathrm{eq}}] &= \sum_{\boldsymbol{X}} P_{\mathrm{Gibbs}}^{\mathrm{eq}}(\boldsymbol{X}) H(\boldsymbol{X}) + \frac{1}{\beta} \sum_{\boldsymbol{X}} P_{\mathrm{Gibbs}}^{\mathrm{eq}} \ln P_{\mathrm{Gibbs}}^{\mathrm{eq}}(\boldsymbol{X}) \\
F &= U - TS
\end{aligned}$$

The BN distribution yields a different result

$$
\begin{aligned}
F[P_{\text{BN}}^{\text{eq}}] &= \sum_{\boldsymbol{X}} P_{\text{BN}}^{\text{eq}}(\boldsymbol{X}) H(\boldsymbol{X}) + \frac{1}{\beta} \sum_{\boldsymbol{X}} P_{\text{BN}}^{\text{eq}} \ln P_{\text{BN}}^{\text{eq}}(\boldsymbol{X}) \\
&= \sum_{\boldsymbol{X}} \prod_j P(X_j \mid \mathbf{Pa}_j) \sum_i \phi_i(X_i, \mathbf{Pa}_i) + \frac{1}{\beta} \sum_{\boldsymbol{X}} \prod_j P(X_j \mid \mathbf{Pa}_j) \sum_i \ln P(X_i \mid \mathbf{Pa}_i) \\
&= \sum_i \sum_{\boldsymbol{X}} \left( \prod_j P(X_j \mid \mathbf{Pa}_j) \right) \phi_i(X_i, \mathbf{Pa}_i) + \frac{1}{\beta} \sum_i \sum_{\boldsymbol{X}} \left( \prod_j P(X_j \mid \mathbf{Pa}_j) \right) \ln P(X_i \mid \mathbf{Pa}_i) \\
&= \sum_i \sum_{X_i, \mathbf{Pa}_i} P(X_i, \mathbf{Pa}_i) \phi_i(X_i, \mathbf{Pa}_i) + \frac{1}{\beta} \sum_i \sum_{X_i, \mathbf{Pa}_i} P(X_i, \mathbf{Pa}_i) \ln P(X_i \mid \mathbf{Pa}_i) \\
&= \sum_i \sum_{\mathbf{Pa}_i} P(\mathbf{Pa}_i) \sum_{X_i} P(X_i \mid \mathbf{Pa}_i) \phi_i(X_i, \mathbf{Pa}_i) + \frac{1}{\beta} \sum_i \sum_{\mathbf{Pa}_i} P(\mathbf{Pa}_i) \sum_{X_i} P(X_i \mid \mathbf{Pa}_i) \ln P(X_i \mid \mathbf{Pa}_i) \\
&= \sum_i \sum_{\mathbf{Pa}_i} P(\mathbf{Pa}_i) \big\langle \phi_i(X_i, \mathbf{Pa}_i) \big\rangle_{P(X_i | \mathbf{Pa}_i)} - \frac{1}{\beta} \sum_i \sum_{\mathbf{Pa}_i} P(\mathbf{Pa}_i) S_i(\mathbf{Pa}_i) \\
&= \sum_i \sum_{\mathbf{Pa}_i} P(\mathbf{Pa}_i) U_i(\mathbf{Pa}_i) - \frac{1}{\beta} \sum_i \sum_{\mathbf{Pa}_i} P(\mathbf{Pa}_i) S_i(\mathbf{Pa}_i) \\
&= \sum_i \big\langle U_i(\mathbf{Pa}_i) \big\rangle_{P(\mathbf{Pa}_i)} - T \big\langle S_i(\mathbf{Pa}_i) \big\rangle_{P(\mathbf{Pa}_i)} \\
&= \sum_i \big\langle F_i(\mathbf{Pa}_i) \big\rangle_{P(\mathbf{Pa}_i)}
\end{aligned}
$$

where we defined three local, node-specific thermodynamic quantities that each depends on the parent configuration

$$
\begin{aligned}
U_i(\mathbf{Pa}_i) &= \sum_{X_i} P(X_i \mid \mathbf{Pa}_i) \phi_i(X_i, \mathbf{Pa}_i) \\
S_i(\mathbf{Pa}_i) &= - \sum_{X_i} P(X_i \mid \mathbf{Pa}_i) \ln P(X_i \mid \mathbf{Pa}_i) \\
F_i(\mathbf{Pa}_i) &= U_i(\mathbf{Pa}_i) - T S_i(\mathbf{Pa}_i) = -\frac{1}{\beta} \ln \sum_{x_i} e^{-\beta \phi_i(x_i, \mathbf{Pa}_i)}
\end{aligned}
$$

$U_i$ is the mean local energy potential, $S_i$ is the local entropy, and $F_i$ is the local free-energy. We can average over the parent configurations, $\langle \cdot \rangle_{P(\mathbf{Pa}_i)}$ to find local node-level properties. Finally summing these node-level properties, we recover the global thermodynamic estimates given the BN distribution. From the Gibbs variational principle

$$
F[P_{\text{BN}}^{\text{eq}}] = F + \frac{1}{\beta} D_{\text{KL}}(P_{\text{BN}}^{\text{eq}}(\boldsymbol{X}) \,||\, P_{\text{Gibbs}}^{\text{eq}}(\boldsymbol{X}))
$$

$$
\rightarrow \sum_i \big\langle F_i(\mathbf{Pa}_i) \big\rangle_{P(\mathbf{Pa}_i)} \geq F
$$

with equality holding when these two distributions coincide.

Plugging the local quantities back into $H_{\text{eff}}^{\text{eq}}(\boldsymbol{X})$, which is the direct, $-\frac{1}{\beta} \ln P_{\text{BN}}^{\text{eq}}(\boldsymbol{X})$, from before

$$
\begin{aligned}
H_{\text{eff}}^{\text{eq}}(\boldsymbol{X}) &= \sum_i \phi_i(X_i, \mathbf{Pa}_i) - F_i(\mathbf{Pa}_i) \\
&= \sum_i \phi_i(X_i, \mathbf{Pa}_i) - \big\langle \phi_i(X_i, \mathbf{Pa}_i) \big\rangle_{P(X_i | \mathbf{Pa}_i)} + T S_i(\mathbf{Pa}_i)
\end{aligned}
$$

With the new local thermodynamic quantities, the first line illustrates how $H_{\text{eff}}^{\text{eq}}(\boldsymbol{X})$ is a sum of local microstate energies with each corrected by the local free-energy given the specific parent configuration. Substituting the local free-energy in the second line, we find that the BN energy is the deviation of microstate energy of the observed configuration relative to the average microstate energy given the observed parent configuration. For every parent configuration, there is a parent-configuration-dependent offset proportional to the local conditional entropy.

##### 3. Consideration of Sample Space Subsets

We can also specify how the learned energy potential and thermodynamic-like quantities relate to subsets of the entire system. Consider $k$ disjoint and collectively exhaustive subsets of the configuration space,

$$\Omega = \bigsqcup_k \Omega_k.$$

Because every configuration $\boldsymbol{X}$ belongs to exactly one subset, for $\boldsymbol{X} \in \Omega_k$,

$$P(\boldsymbol{X}) = \sum_k P(\boldsymbol{X} \mid \Omega_k) P(\Omega_k) = \pi_k P_k(\boldsymbol{X}),$$

where $\pi_k = P(\Omega_k)$ and $P_k(\boldsymbol{X}) = P(\boldsymbol{X} \mid \Omega_k)$. The value, $\pi_k$, is estimated from population counts for each subset $\Omega_k$ and $P_k(\boldsymbol{X})$ is estimated from the factored Bayesian network factorization CPTs, conditioned on counting node-parent-joint configurations within the subpopulation $\Omega_k$. Then

$$S_{\text{eff}} = -\sum_{\boldsymbol{X}} P(\boldsymbol{X}) \ln P(\boldsymbol{X}) = -\sum_k \pi_k \sum_{\boldsymbol{X} \in \Omega_k} P_k(\boldsymbol{X}) \ln P_k(\boldsymbol{X}) + S_\Omega$$

where $S_\Omega = -\sum_k \pi_k \ln \pi_k$, is the Shannon entropy of the paritioining into $\Omega_k$.

$$\begin{aligned}
F[P_{\text{BN}}^{\text{eq}}] &= \sum_{\boldsymbol{X}} P_{\text{BN}}^{\text{eq}}(\boldsymbol{X}) H(\boldsymbol{X}) + \frac{1}{\beta} \sum_{\boldsymbol{X}} P_{\text{BN}}^{\text{eq}}(\boldsymbol{X}) \ln P_{\text{BN}}^{\text{eq}}(\boldsymbol{X}) \\
&= \sum_k \pi_k \sum_{\boldsymbol{X} \in \Omega_k} P_k(\boldsymbol{X}) H(\boldsymbol{X}) + \frac{1}{\beta} \sum_k \pi_k \sum_{\boldsymbol{X} \in \Omega_k} P_k(\boldsymbol{X}) \ln P_k(\boldsymbol{X}) - \frac{1}{\beta} S_\Omega \\
&= \sum_k \pi_k \sum_{\boldsymbol{X} \in \Omega_k} \prod_j P_k(X_j \mid \mathbf{Pa}_j) \sum_i \phi_i(X_i, \mathbf{Pa}_i) + \frac{1}{\beta} \sum_k \pi_k \sum_{\boldsymbol{X} \in \Omega_k} \prod_j P_k(X_j \mid \mathbf{Pa}_j) \sum_i \ln P_k(X_i \mid \mathbf{Pa}_i) - \frac{1}{\beta} S_\Omega \\
&= \sum_k \pi_k \sum_i \sum_{\boldsymbol{X} \in \Omega_k} \left( \prod_j P_k(X_j \mid \mathbf{Pa}_j) \right) \phi_i(X_i, \mathbf{Pa}_i) + \frac{1}{\beta} \sum_k \pi_k \sum_i \sum_{\boldsymbol{X} \in \Omega_k} \left( \prod_j P_k(X_j \mid \mathbf{Pa}_j) \right) \ln P_k(X_i \mid \mathbf{Pa}_i) - \frac{1}{\beta} S_\Omega \\
&= \sum_k \pi_k \sum_i \sum_{X_i, \mathbf{Pa}_i} P_k(X_i, \mathbf{Pa}_i) \phi_i(X_i, \mathbf{Pa}_i) + \frac{1}{\beta} \sum_k \pi_k \sum_i \sum_{X_i, \mathbf{Pa}_i} P_k(X_i, \mathbf{Pa}_i) \ln P_k(X_i \mid \mathbf{Pa}_i) - \frac{1}{\beta} S_\Omega \\
&= \sum_k \pi_k \sum_i \sum_{\mathbf{Pa}_i} P_k(\mathbf{Pa}_i) \sum_{X_i} P_k(X_i \mid \mathbf{Pa}_i) \phi_i(X_i, \mathbf{Pa}_i) + \frac{1}{\beta} \sum_k \pi_k \sum_i \sum_{\mathbf{Pa}_i} P_k(\mathbf{Pa}_i) \sum_{X_i} P_k(X_i \mid \mathbf{Pa}_i) \ln P_k(X_i \mid \mathbf{Pa}_i) - \frac{1}{\beta} S_\Omega \\
&= \sum_k \pi_k \sum_i \sum_{\mathbf{Pa}_i} P_k(\mathbf{Pa}_i) \big\langle \phi_i(X_i, \mathbf{Pa}_i) \big\rangle_{P_k(X_i \mid \mathbf{Pa}_i)} - \frac{1}{\beta} \sum_k \pi_k \sum_i \sum_{\mathbf{Pa}_i} P_k(\mathbf{Pa}_i) S_{k,i}(\mathbf{Pa}_i) - \frac{1}{\beta} S_\Omega \\
&= \sum_k \pi_k \sum_i \sum_{\mathbf{Pa}_i} P_k(\mathbf{Pa}_i) U_{k,i}(\mathbf{Pa}_i) - \frac{1}{\beta} \sum_k \pi_k \sum_i \sum_{\mathbf{Pa}_i} P_k(\mathbf{Pa}_i) S_{k,i}(\mathbf{Pa}_i) - \frac{1}{\beta} S_\Omega \\
&= \sum_k \pi_k \sum_i \big\langle U_{k,i}(\mathbf{Pa}_i) \big\rangle_{P_k(\mathbf{Pa}_i)} - T \sum_k \pi_k \sum_i \big\langle S_{k,i}(\mathbf{Pa}_i) \big\rangle_{P_k(\mathbf{Pa}_i)} - T S_\Omega \\
&= \sum_k \pi_k U_k - T \sum_k \pi_k S_k - T S_\Omega
\end{aligned}$$

and we define the following subset-node specific thermodynamic-like quantities

$$\begin{aligned}
U_{k,i}(\mathbf{Pa}_i) &= \sum_{X_i} P_k(X_i \mid \mathbf{Pa}_i) \phi_i(X_i, \mathbf{Pa}_i), \\
S_{k,i}(\mathbf{Pa}_i) &= -\sum_{X_i} P_k(X_i \mid \mathbf{Pa}_i) \ln P_k(X_i \mid \mathbf{Pa}_i), \\
F_{k,i}(\mathbf{Pa}_i) &= U_{k,i}(\mathbf{Pa}_i) - T S_{k,i}(\mathbf{Pa}_i),
\end{aligned}$$

and the following subset specific thermodynamic-like quantities

$$
\begin{aligned}
U_k &= \sum_{\boldsymbol{X}\in\Omega_k} P_k(\boldsymbol{X})H(\boldsymbol{X}) = \sum_i \left\langle U_{k,i}(\mathbf{Pa}_i)\right\rangle_{P_k(\mathbf{Pa}_i)}, \\
S_k &= -\sum_{\boldsymbol{X}\in\Omega_k} P_k(\boldsymbol{X})\ln P_k(\boldsymbol{X}) = \sum_i \left\langle S_{k,i}(\mathbf{Pa}_i)\right\rangle_{P_k(\mathbf{Pa}_i)}, \\
F_k &= U_k - TS_k = \sum_i \left\langle F_{k,i}(\mathbf{Pa}_i)\right\rangle_{P_k(\mathbf{Pa}_i)},
\end{aligned}
$$

with the system variational free-energy including a correction due to the partitioning scheme of $\Omega_k$ and is

$$
F[P_{\mathrm{BN}}^{\mathrm{eq}}] = \left\langle F_k\right\rangle_{\pi_k} - TS_\Omega
$$

#### 4. Susceptibility

The more general case of the gene-to-gene sensitivity is the susceptibility from statistical mechanics. We compute

$$
\frac{\partial}{\partial_{\mathrm{Pa}_{ij}}}\langle X_i\rangle_{P(X_i|\mathbf{Pa}_i)} = -\beta \mathrm{Cov}_{P(X_i|\mathbf{Pa}_i)}\left(X_i, \frac{\partial}{\partial_{\mathrm{Pa}_{ij}}}\phi_i(X_i, \mathbf{Pa}_i)\right)
$$

where the covariance is computed over the learned analytical conditional distribution. This is a measure of sensitivity of the expected value of the variable to changes in one of its parents. The analytical form provided by our procedure gives us an analytical suscepbility as a function of $X_i, \mathbf{Pa}_i$.

#### 5. Results

**5.A. scRNA-seq Data.** We use 372 cell type marker genes and perform two experiments. First, we learn the entire energy functional from all 263k cells. We then perform a leave-out experiment by removing all B-cell developmental stages beyond CLP and predict the energy of the removed cells. The learned analytical functions can be evaluated on these excluded states, and the principal stage-dependent trends are preserved (Fig. S1).

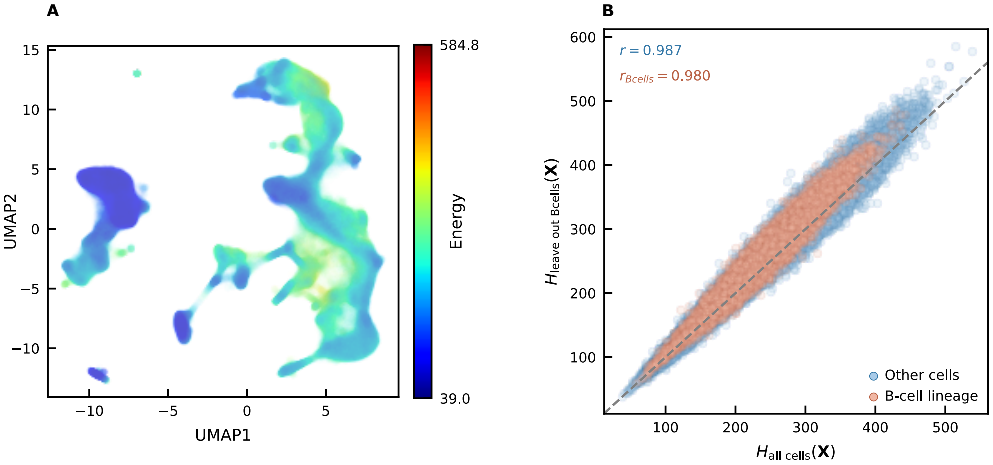


**Fig. S1.** Stability of reconstruction of $H(\boldsymbol{X}) = \sum_{i\in \text{Genes}} \phi_i(X_i, \mathbf{Pa}_i)$. (A) The training data excluded all B-cell developmental stages beyond common lymphoid progenitors (CLP) (see Fig. 5B). (B) Reconstruction of the global energy, $H(\boldsymbol{X})$, for the observed cells (blue) and the unobserved B-cells (red) yielding Pearson r values of $r = 0.987$ and $r = 0.980$, respectively.

Unlike the clock model examples, which were constructed out of quantized data, we discretized each gene independently in the scRNA-seq data, resulting in four bins. The lowest bin contains all zero entries for a gene and the remaining distribution was quantized into three bins following a max-entropy binning strategy. We run the BNOmics algorithm scored with the minimum uncertainty scoring function (1, 2) on the $263\text{k} \times 372$ discretized dataset and produce a BN.

Considering the problem of the range for each input variable of the analytical energy model, we scale the pre-processed values of the original data to fall strictly between 0 and 2. Then, when mapping back from the quantized dataset, each integer bin value is mapped to the mean of the data that falls in the max-entropy bin of the original data. All zeros remain zero, which prevents terms such as $\frac{1}{Y}$ in the analytical function library. For demonstration purposes, we compose the function library out of all possible polynomial combinations of the node and its parent for exponents of $\frac{1}{2}$, 1, 2, and 3, and perform a reduction of the column space of $\boldsymbol{\Theta}$ to simpler functions when two columns are more than 90% correlated.

**5.B. NHANES.** We extract and harmonize all examination and laboratory data from the years 1999-2018 and reduce the feature space to 22 multi-modal variables and $\approx$8k samples. All variables are discretized into clinically relevant bins: ‘low’, ‘healthy’, ‘high’, and ‘extremely high’. Not all variables contain all four bins, and the representation retains clinically defined categories.

We train a BN using the BNOmics algorithm scored with the minimum uncertainty scoring function (1, 2). The function library was determined by all possible polynomial combinations of the node and its parents for exponents of $\pm 1$, $\pm 2$. For any pair of functions with a correlation greater than 95%, we retained the simpler analytical function. The learned BN and the sparse equations are provided in the supplemental materials.

The BN uncovered a moderately strong dependency structure between triglycerides (mg/dL), HDL cholesterol (mg/dL), and body mass index (BMI), denoted by $T$, $C$, and $B$, respectively. Following our sparse learning procedure, we uncover a relationship given by

$$\phi_{\text{Trigly.}}(T, C, B) = -2.11 \frac{C^2}{TB^2}.$$

The sign-reversed local potential duplicates the inverse triglyceride-to-HDL-C orientation of SPISE, both relationships incorporating BMI and congruent with clincally established triglyceride-to-HDL-C reatio (3, 4). Triglycerides and BMI also appear in the triglyceride-glucose-BMI index (TyG-BMI):

$$\text{TyG-BMI} = \ln \left( \frac{\text{fasting triglycerides (mg/dL)} \times \text{fasting glucose (mg/dL)}}{2} \right) \times \text{BMI}$$

TyG-BMI was found to be a surrogate marker of insulin resistance in multiple studies (5, 6), including a previous analysis of the U.S. NHANES data. The multiplicative relationship discovered by our procedure is thus qualitatively consistent with the TyG-BMI index.

We performed a stability test of the recovered expression. We repeated the learning procedure from randomly initialized weight vectors and observed repeated convergence to the single equation above. Among single-function solutions, the reported expression had the lowest final KL divergence (Fig. S4). In the case of other local energy functions, the complexity and parsimony of the learned expressions depend on the choice of candidate library.

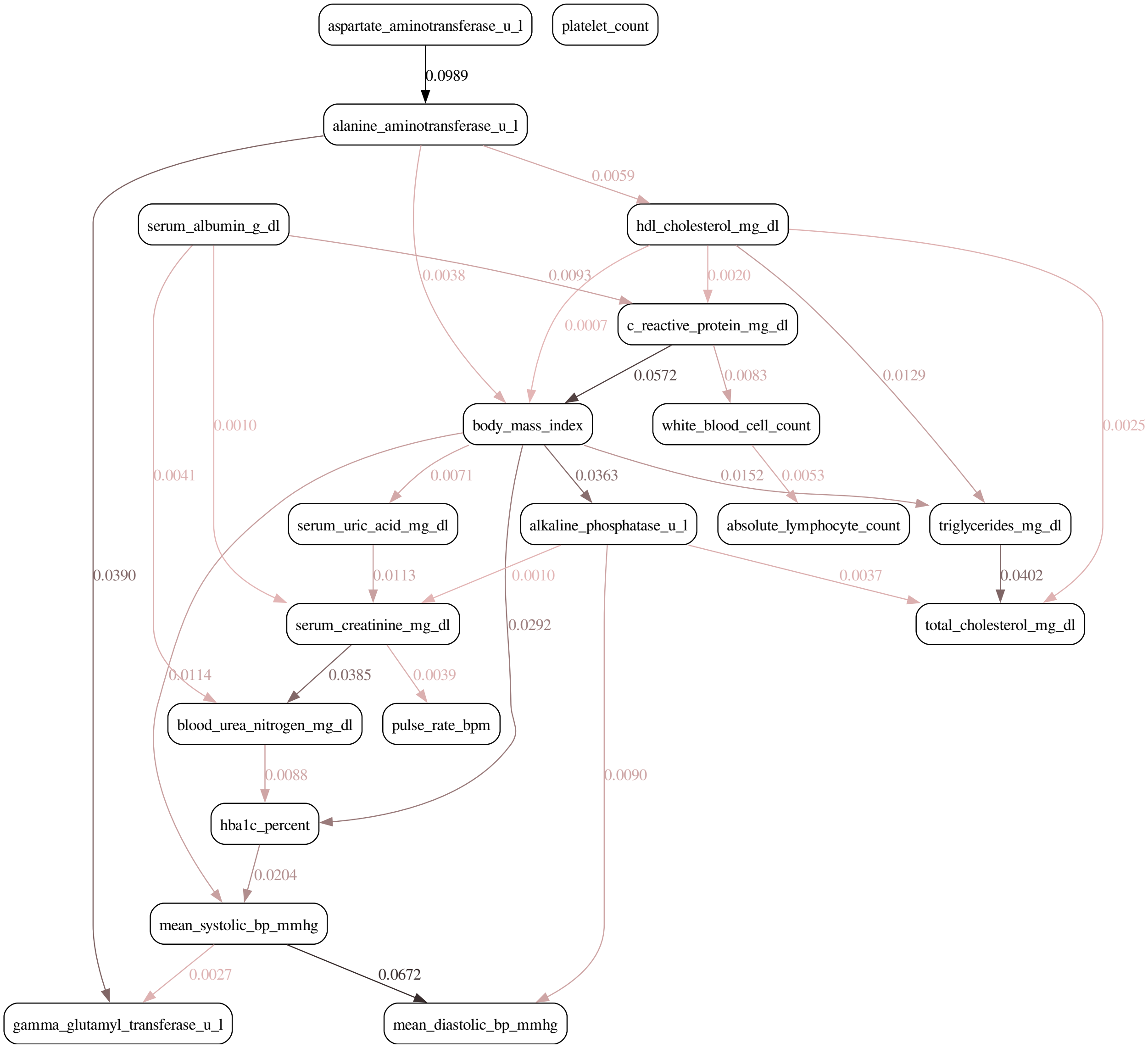


**Fig. S2.** Bayesian Network for the NHANES 1999-2018 dataset.

### 6. Stability and Sensitivity

**6.A. scRNA-seq Analytical Expression.** In order to test the robustness of the analytical expression found in Fig. 5A, we ran 100 runs of the sparse regression on the same 321 analytical function library of the six variables, *BST2*. *CD164*, *SPINK2*, *BLVRB*, *CTSS*, *STMN1*. Each run was initialized with a random parameter vector illustrating repeated convergence to the same analytical expression (Fig. S3)

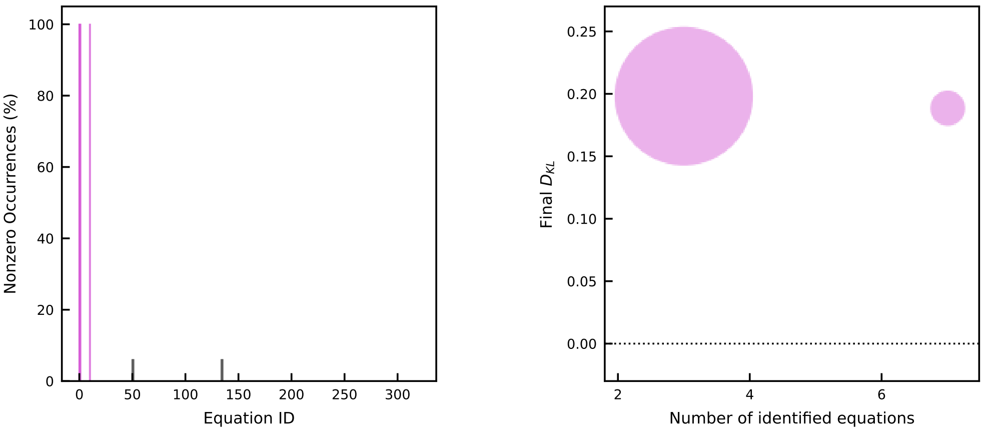


**Fig. S3.** 100 repeated runs from random initial parameter vectors for the *BST*, *SPINK2*, *CD164* relationship. The function library was the same each time with 321 candidate functions of all five parent variables. (*left*) Percentage of times each function was identified. (*right*) Correspondence between number of identified equations after the sparse regression training and the final KL divergence. The size of the circle indicates how often that result was converged upon within the 100 runs. Purple represents occurrences when the identified equation in the main text was identified. For all runs, $\ell_0 = 1.41, \ell_1 = 0.6, \ell_2 = 1 \times 10^{-7}$ were used.

**6.B. NHANES Analytical Expression.** We also performed 100 runs as above on the NHANES analytical relationship between triglycerides, HDL-cholesterol, and BMI. The function library contained 28 expressions of the three variables and each run was initialized to a random parameter vector. We repeat the 100 runs multiple times with modified thresholding ($\ell_0$) and LASSO ($\ell_1$) hyperparameters of the loss functions (Fig. S4).

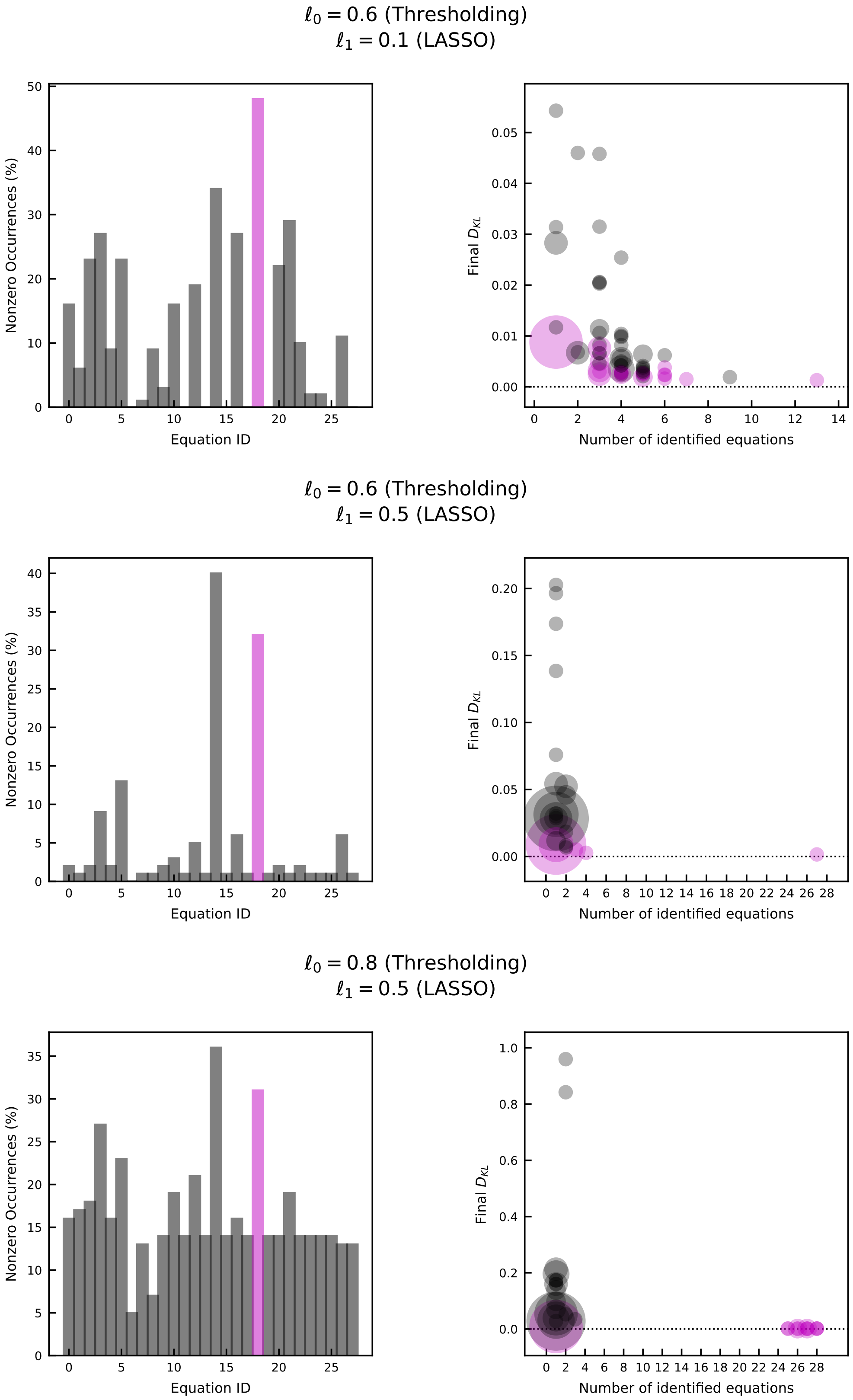


**Fig. S4.** 100 repeated runs from random initial parameter vectors for the NHANES metabolic triad. The function library was the same each time with 28 candidate functions. (*left*) Percentage of times each function was identified. (*right*) Correspondence between number of identified equations after the sparse regression training and the final KL divergence. The size of the circle indicates how often that result was converged upon within the 100 runs. Purple represents occurrences when the identified equation in the main text was identified. (*top*) $\ell_0$ and $\ell_1$ used in the main text. (*middle*) Results after modifying the LASSO parameter. (*bottom*) Results after modifying the Thresholding parameter.
